# Quantitative proteomic investigation of field pea (*Pisum sativum*) responses to Humalite application in the field

**DOI:** 10.64898/2026.12.07.772056

**Authors:** Lauren E. Grubb, F. Guerrero-Zurita, Linda Y. Gorim, Uhrig R. Glen

## Abstract

Humic substances are increasingly being used as biostimulants to improve crop productivity and nutrient use efficiency, yet the molecular responses underpinning the effects they elicit in field-grown crops, especially leguminous crops, remains poorly resolved from a field perspective. Humalite is a naturally oxidized, humic acid-rich substance low in heavy metals. Under controlled conditions it has been shown to enhance the growth and yield of several crops, but its molecular effects on field-grown pulse crops remains unresolved. Here, we combine agronomic measurements with label-free BoxCarDIA quantitative proteomics to examine field pea (*Pisum sativum*) responses to five Humalite application rates ranging from 0 – 800 kg ha^-1^ across two field sites differing in soil properties and growing-season precipitation. Although yield, seed weight and nodule number differed between sites, Humalite was found to have no significant effect on these growth traits at either site. However, Humalite was found to have a substantial effect on the leaf proteome, where a total of 2,081 and 2,154 of the 7,327 quantified proteins significantly changed at each site, respectively. Proteome changes were largely balanced at the site experiencing more precipitation, with Humalite inducing more growth- and development-related processes, whereas at the drier site there was an overall trend of proteome down-regulation, with up-regulated processes having more to do with stress response priming. Additionally, we uncover a general role for Humalite in ABA- and drought-response signaling when comparing data acquired here to that previously acquired as part of a wheat field study. Overall, our findings suggest that Humalite reprograms the pea proteome in a site-dependent manner without a measurable difference in yield, underscoring the importance of evaluating soil amendments using different crops and under field conditions.

## INTRODUCTION

Field pea (*Pisum sativum*), one of the earliest domesticated crops, remains agronomically important around the globe, being actively cultivated in over 90 countries (FAO, 2023). Pea also represents a critical research crop, having provided pioneering genetic information dating back to the era of Gregor Mendel. Today, peas remain of great agricultural importance, where they are often used in crop rotational practices to enhance biological nitrogen fixation, thereby decreasing fertilizer requirements and offering to optimize soil health (Zhang *et al*., 2025). Peas are also a source of protein for many food products, including as a food emulsifier, and as a substitution for cereal flours, fats and various meat products (Shanthakumar *et al*., 2022).

The increasing global population is placing greater demands on agricultural productivity, prompting an escalated reliance on synthetic chemical inputs. However, traditional farming practices suffer from low nitrogen use efficiency (NUE), with up to 50-70% of applied nitrogen (N) and phosphorus (P) fertilizer lost to either microbial volatilization, surface runoff and/or subsurface leaching (Lu and Tian, 2017). This inefficiency can cause severe environmental damage, manifesting in aquatic eutrophication, increased greenhouse gas emissions (e.g., nitrous oxide; N_2_O), and soil acidification, while a substantial fraction of applied nutrients become chemically immobilized in non-bioavailable complexes (Sinha *et al*., 2017). For pulse crops such as pea, excessive synthetic N application can present a dual challenge by actively suppressing biological nitrogen fixation through feedback inhibition of nodule development (Van Noorden *et al*., 2016).

Recently, there has been a shift in focus towards the prioritization of more sustainable biostimulant technologies to increase yields, including the use of humic substances (HS) as organic soil amendments. HS are naturally occurring substances derived from the decomposition of plant and animal materials (Ampong *et al*., 2022; Lumactud *et al*., 2022). They can be classified as humic acids (HA), fulvic acids (FA) and humins, depending on their solubility in water, acidic or alkaline solutions (de Melo *et al*., 2016). Several studies investigating the impacts of HS on legumes have reported improved plant growth and development and root nodulation (Tan and Tantiwiramanond, 1983; Til’ba and Sinegovskaya, 2012; Guo Gao *et al*., 2015; Maji *et al*., 2017; Capstaff *et al*., 2020; Reis de Andrade da Silva *et al*., 2021). Although there are several studies examining direct effects of HS on plant yield and morphological outcomes, there remains a substantial lack of knowledge about the underlying molecular effects these compounds have on plants. To date, several transcriptomic and microarray analyses have been performed (Trevisan *et al*., 2011; Jannin *et al*., 2012; Zanin *et al*., 2018; Souza *et al*., 2022), reporting changes in primary metabolism, photosynthesis, cell cycle, auxin signaling and stimulation of stress responses as potential reasons for yield and growth improvements with humic acid addition. However, most of these studies have been performed in controlled growth environments, using a variety of different humic sources, with none having been performed in legumes. In addition, transcriptional responses are known to be a poor indicator of protein-level changes, which are closer to functional outcomes (Liu *et al*., 2016a; Graf *et al*., 2017; Mehta *et al*., 2026, Preprint). Thus, defining the proteome level responses of legume crops to HS in the field is critical for our understanding of their potential under differing real-world conditions.

Among commercial HS products, Humalite has been gaining traction as an agricultural soil amendment across western Canada. Humalite is a high-grade, naturally oxidized coal bed derivative rich in humic acids. It was formed in a unique freshwater environment, yielding little to no heavy metal concentration, rendering it very useful for agricultural applications. Several controlled greenhouse studies have reported enhanced growth, yield, protein content and N use efficiency with the addition of Humalite (Laskosky *et al*., 2020; Rathor *et al*., 2024a, *c*,b, 2025). In addition, a multi-year field study on wheat and canola showed agronomic benefits relating to the addition of Humalite with urea in the field, particularly in dry years (Nallanthighal *et al*., 2024), with proteome changes most dramatic under conditions involving lower urea (Grubb *et al*., 2025). With proteins representing the functional units of all living cells, Grubb *et al*., (2025) found that Humalite stimulated C/N metabolism, protein folding, heat responses, and vesicle transport, particularly under conditions without additional urea fertilizer, indicating a greater impact of Humalite under low nutrient conditions. However, it remained unknown how this would translate to leguminous crops, which are capable of biological nitrogen fixation.

Despite growing evidence supporting agronomic benefits of Humalite, the plant molecular responses remain poorly resolved, which in turn masks the true potential of Humalite and the conditions under which it may prove most useful. This is particularly true when evaluated under natural environmental field conditions that maintain variability across distinct geographic locations and soil types, and among different crops. The field environment can provide variable abiotic stresses to crops, including soil texture, organic matter baselines, pH and microclimate. Consequently, physiological outcomes observed under controlled growth environment conditions can fail to capture this complexity, and correspondingly, the complex bioactivity of HS applications in real-world agricultural settings.

To aid in resolving this, we employ a label-free quantitative proteomic approach to investigate the systemic response of pea to Humalite application across two distinctly different agricultural field sites in Alberta that differ in soil organic matter and amount of precipitation. Our results demonstrate distinct Humalite-induced proteome changes across these sites. Collectively, not only does our study contribute to an increased molecular understanding of the cellular processes underpinning Humalite responses, it highlights the need for an expansion of field-based proteomics to better define how amendment technologies such as Humalite, induce responses under different environmental conditions and field environments across a diversity of crops.

## MATERIALS AND METHODS

### Study sites and plant growth

Two field sites in Alberta, Canada were used to conduct small plot field trials in the 2024 growing season. The trials were performed on no-tilled land at (1) St. Albert Research Station, University of Alberta (53.696596, -113.632869) and (2) Battle River Research Group (BRRG) near Forestburg, Alberta (52.55514, -111.83294). The soil at the St. Albert site is classified as Luvic Chernozem (IUSS Working Group WRB, 2022), with soil texture silty clay loam (sand 6%, silt 56%, and clay 38%), and at BRRG soil is described as Haplic Kastanozem (IUSS Working Group WRB, 2022), with soil texture loam (sand 40%, silt 49%, and clay 21%). Field pea was grown on barley and wheat stubble at the at St. Albert and BRRG sites respectively. The St. Albert field trial was conducted from May 3, 2024, with proteomics sampling done on June 20, 2024, whereas the BRRG field trial was seeded on May 27, 2024, with proteomics sampling done on July 12, 2024.

### Experimental design and treatments

The field experiment was performed using a split-plot design with four replicates totaling 20 plots per site. The subplots contained Humalite (supplied by WestMet Ag., Hanna Alberta) at 5 different rates: 0, 100, 200, 400, 800 lb/ac (0, 112.1, 224.2, 448.3, 896.7 kg ha^-1^). A lab analysis of Humalite performed in 2020 has indicated that Humalite consists of 61-88% humic acids depending on texture, negligible amounts of nutrients, and low levels of micronutrients and heavy metals (Loring Laboratories Ltd.; File No: RC20-0257; (Rathor *et al*., 2024a). Humalite is exclusively found within the holdings of the Sheerness Coal mine (recently: WestMet Ag) in large deposits, in a 20 km area southeast of Hanna, Alberta, Canada. Humalite is extracted from shallow deposits and believed to be a natural product of organic matter decomposition in a freshwater environment during coal formation during the Ice Age. This distinguishes Humalite from other humic substances, which contain higher levels of heavy metals resulting from salt water depositional environments (Nallanthighal *et al*., 2024). Phosphorus (P) was also applied at a recommended rate based on soil tests of 50.44 kgha^-1^. Humalite was side-banded during seeding.

### Crop establishment, sampling and data collection

Two yellow field pea (*Pisum sativum*) varieties: CDC Meadow (at the St. Albert site) and AAC Carver (at the BRRG site) were evaluated. At St. Albert, peas were seeded using a Fabro seeder (eight rows) with 7 inch of row spacing, and at BRRG with a small plot seeder, Fabro drill mounted with six TechnoTill openers with 9 inch of row spacing. Seeding, sampling (for proteomics) and harvesting dates as well as pre-burn and in-crop herbicides used at each site are listed in **Table 1**. Peas were harvested at crop maturity. Data on the grain yield, yield parameters and grain moisture content were collected during harvest. Crops were harvested with a Wintersteiger Classic harvester at both sites. Quality parameters assessed included the 100-kernel weight (TKW). Yield was adjusted to 12% seed moisture content using the following formula: Adjusted yield (kg ha^-1^) = (Harvest yield) x [(100-Moisture content (%)) / (100-Moisture content (%))] Sampling for proteomics was performed at BBCH 15-16 (7-8 nodes) at St. Albert and at BBCH stage 51-61 (13-14 nodes; beginning to flower) at BRRG. Samples were taken from three out of four replicates per Humalite treatment; three to four pea leaves were rapidly collected from multiple random plants within each plot, forming three biological replicates per subplot, leading to a total of n = 9 total replicates for each treatment. Harvested leaves were flash-frozen in liquid nitrogen and dry ice was used to transport the samples back to the laboratory, followed by storage at -80□ prior to processing.

**Table 1.** Site characterization and agronomic details.

| **Properties** | **St. Albert** | **BRRG** |
|---|---|---|
| pH | 7.1 | 4.8 |
| SOM (g kg-1) | 11% | 4.7 |
| NO3-N (mg kg-1) | 11 ppm | 11 |
| CEC (cmol kg-1) | N/A | 19.7 |
| Mg (mg kg-1) | N/A | 254 |
| Ca (mg kg-1) | N/A | 1150 |
| Na (mg kg-1) | N/A | 131 |
| Al (mg kg-1) | N/A | 688 |
| P (ppm) | 28 | 42 |
| K (ppm) | 240 | 190 |
| S (ppm) | 33 | 29 |
| Seeding Date | 03-May-24 | 27-May-24 |
| Proteomics sampling date | 20-Jun-24 | 12-Jul-26 |
| Harvesting date | 05-Sep-24 | 09-Sep-24 |
| Pre-seed herbicides | Glyphosate | Glyphosate |
| In-crop herbicides | N/A | Odessey/Merge |
| pea varieties | CDC Meadows | AAC Carver |

### Tissue processing, protein extraction and trypsin digestion

Leaf sample tissue was ground to a fine powder under liquid nitrogen, and aliquoted into 100 mg tissue per sample prior to processing. Homogenized tissue was resuspended at a sample : buffer ratio of 1:2 (w/v) in extraction buffer (50 mM Tris-HCl pH 8.0, 4% (w/v) SDS). Samples were boiled at 95□ with shaking for 10 min and subsequently clarified by centrifugation at 20 000 x g for 5 min. Protein concentration was determined using Bradford and samples were normalized to 100 µg in a volume of 250 µL. Reduction was performed using 10 mM dithiothreitol (DTT) at 95□, prior to cooling to room temperature with subsequent alkylation with 30 mM iodoacetamide for 30 min in dark. Samples were then quenched with 10 mM DTT to stop the reaction. Peptide pools were generated using a KingFisher APEX (Thermo Fisher Scientific) automated sample preparation overnight with sequencing grade trypsin (V5113; Promega) as described in Mehta et al., (2022). Samples were then acidified with trifluoroacetic acid (TFA) to a final concentration of 0.5% (v/v). Desalting was performed with Omix C18 pipette tips (Agilent) using an OT-2 liquid handling robot (Opentrons Labworks Inc). Desalted peptides were dried down in a speed vac and stored at -80 prior to re-suspension in 3% (v/v) ACN / 0.1% (v/v) FA for injection into the mass spectrometer.

### LC-MS/MS analysis

Peptides were analyzed using a FAIMSpro enabled Fusion LUMOS Tribrid Orbitrap mass spectrometer (Thermo Fisher Scientific) operated in data-independent acquisition (DIA) mode using BoxCarDIA (Mehta *et al*., 2022; Rodriguez Gallo *et al*., 2023). One µg of peptide was injected using an Easy-nLC 1200 (Thermo Fisher Scientific) and a 15 cm Easy-Spray PepMap C18 Column (ES906; ThermoFisher Scientific). Peptides elution was done at 1.2 µL/min using a solvent B gradient of 0.1% (v/v) FA in 80% (v/v) ACN from 4% to 41% solvent B (0 to 21 min). The positive ion spray voltage used was 2.3 kV and ion tube transfer temperature of 300□ with RF lens setting of 40%. BoxCarDIA acquisition was performed as described previously (Mehta *et al*., 2022; Rodriguez Gallo *et al*., 2023) without deviation. In brief, MS1 spectra were acquired using two multiplex targeted SIM scans of 10 BoxCar windows. Full scan MS1 spectra [350-1400 m/z ratio] were acquired with 120 000 resolution at 200 m/z and normalized AGC targets of 100% per BoxCar isolation window. A resolution of 30 000 across 28 38.5 m/z windows with 1 m/z overlap using a dynamic maximum injection time and AGC target of 2000%, with minimum 6 desired points across each peak.

### Data analysis

The acquired raw files were processed with Spectronaut v20.6 (Biognosys AG) using default settings. Spectra were searched using the UniProt *Pisum sativum* proteome (UP001058974). Key search parameters were as follows: trypsin digest allowing two missed cleavages, fixed modifications (carbamidomethyl [C]), variable modifications (oxidation [M]), a peptide spectrum match, and peptide and protein false discovery threshold of 1%. Data was Log2 transformed, globally normalized by median subtractions and significantly changing differentially abundant proteins (DAPs) were determined and corrected for multiple comparisons (Bonferroni-corrected *p value*; *q-value < 0.05*).

### Bioinformatics

Gene Ontology (GO) analyses were performed with the Database for Annotation, Visualization, and Integrated Discovery (DAVID; v 6.8; https://david.ncifcrf.gov/home.jsp), using significantly changing proteins for the indicated categories as a search list and the *P. sativum* proteome as background. Significance threshold was set to a *p value* < 0.01. Fuzzy means clustering was visualized using R version 4.3.1 and the *ggplot2* package. For metabolic pathway analysis and association network analysis, pea gene identifiers were converted to Arabidopsis gene identifiers (AGIs) using UniProt (https://www.uniprot.org/). Metabolic pathway analysis enrichment was done using the Plant Metabolic Network (PMN; https://plantcyc.org/) with significance determined by a Fisher’s exact test threshold p value of <0.01. Association network analysis was performed using the STRING-DB app (https://string-db.org/) in Cytoscape (version 3.10.1; https://cytoscape.org/) with a minimum edge threshold of 0.7 and the CIRCOS enhancedGraphics plugin (version 1.5.5; https://apps.cytoscape.org/apps/). Bar plots and boxplots were made using Graphpad Prism v.9. Completed figures were assembled using Affinity Designer (v. 2.4.1; https://affinity.serif.com/en-us/designer/).

## RESULTS

### Environmental conditions during the field trial

Environmental data was obtained from the Alberta Climate Information Service website (ACIS; Government of Canada & Alberta Government, 2020). The daily average temperatures and total cumulative precipitation at both St. Albert (SA) and BRRG (BR) field sites over the course of the growing season are presented (**Figure 1)**. The growing season temperatures between the two field sites remained relatively similar (**Figure 1a**), however the amount of cumulative rainfall was lower over the growing season at the BR site (**Figure 1b**). Soil cores were obtained, and nutrient levels were determined (**Table 1**). One major factor that differed between the field sites was the pH, with the soil pH at BR being lower (**Table 1**). Thus, our set-up included field pea growing at two different locations in Alberta, Canada, with the BR site having less precipitation and more acidic soil, allowing us to evaluate the effects of Humalite application in peas grown under differing field environmental conditions.

**Figure 1.**
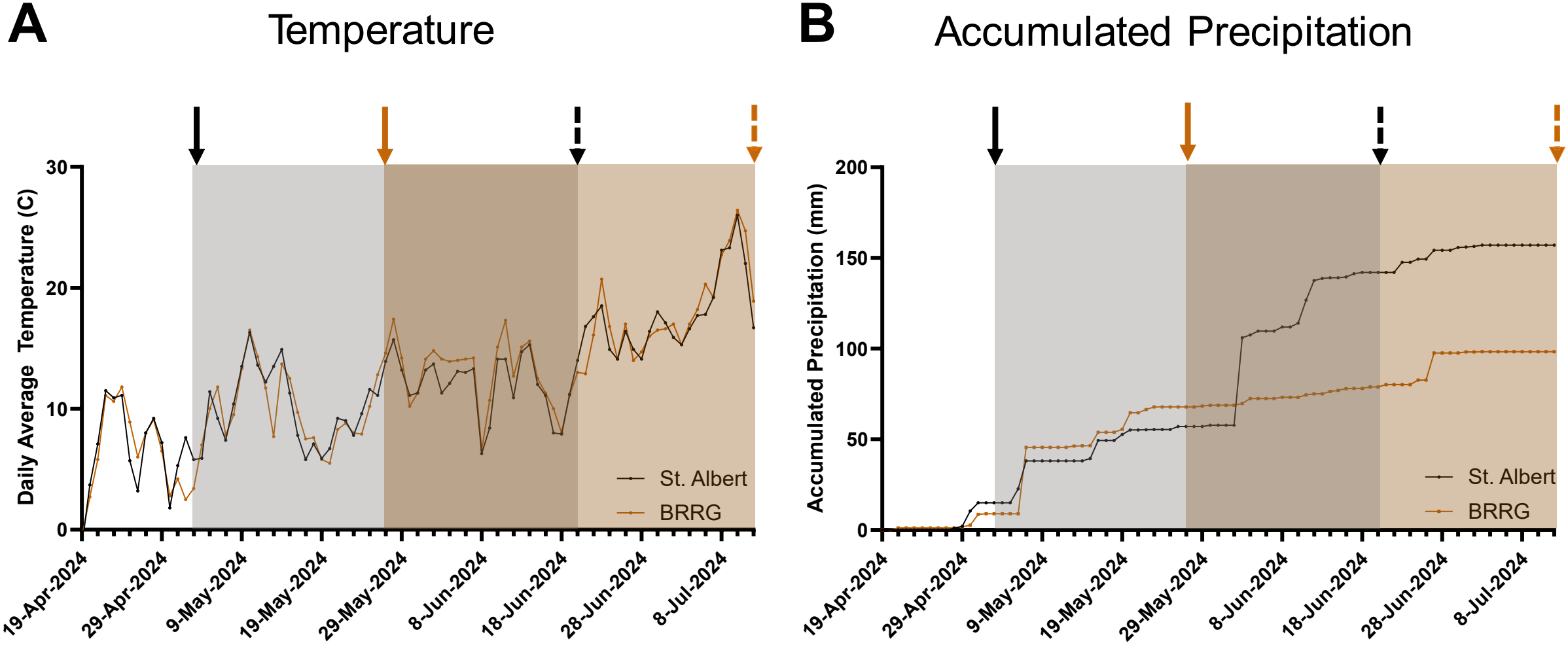
Field environmental conditions. Daily average temperature (A) and cumulative precipitation (B) at St. Albert and Battle River Research Group (BRRG) field sites during the 2024 crop growing season. Environmental data was obtained from the Alberta Climate Information Service (ACIS) website. Black arrows indicate when seeds were sown in St. Albert and dashed arrow when proteomics sampling was performed. Orange full arrow and dashed arrow indicate BRRG sowing and sampling, respectively.

### Effects of Humalite on field pea yield

Growth and yield parameters were determined for the plants under each treatment. When comparing yield, the peas at the SA site had a significantly greater yield (**Figure 2a**), 1000 seed weight (**Figure 2b**), and nodule number (**Figure 2c**) than those at BR. However, when considering Humalite addition as a factor, there was no significant difference in yield, 1000 seed weight or nodule number within treatments at the same site (**Figure 2**). This was an intriguing finding, as field peas had previously been shown to have a greater yield when grown with Humalite under controlled growth conditions in the greenhouse (Rathor *et al*., 2024c), thus underscoring the importance of testing soil amendments under field conditions.

**Figure 2.**
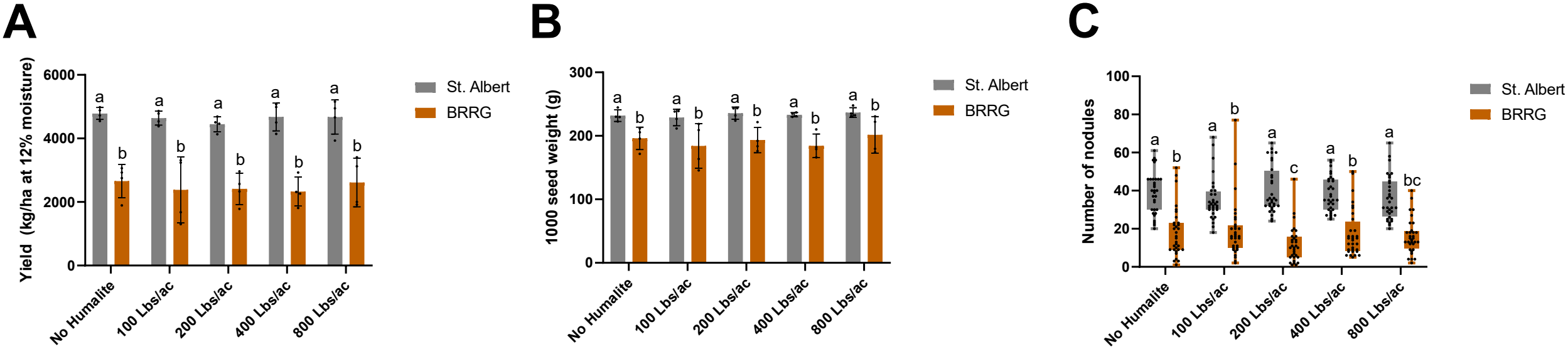
Pea growth and yield data upon Humalite addition. Pea yield (A), 1000 seed weight (B) and nodule number (C) at St. Albert and Battle River Research Group (BRRG) over the 2024 growing season. Error bars represent standard deviation of the mean for n=4 plots for yield. Nodule boxplots indicate min to max from n=32 plants, 8 from each of 4 plots. Statistics performed was a 2-way ANOVA followed by uncorrected Fisher’s LSD posthoc test. Letters represent statistical significance.

### Humalite-induced proteome changes

To understand the molecular changes underpinning the application of Humalite in the field, we sampled pea leaves from each subplot just before flowering at each field site (**Figure 1**). Overall, the observed proteome changes indicate that Humalite broadly alters plant growth and/or metabolic processes but does not elicit an increase in end-of-season yield (**Figure 3a**). In total, we quantified 7,327 proteins across all reps and treatments. We identified a total of 2,081 proteins significantly changing in abundance (DAPs; Log2FC < -0.58 or > 0.58) with any amount of Humalite addition compared to control in SA (wet; Luvic Chernozem), and a total of 2,154 proteins significantly changing with Humalite addition compared to control in BR (dry; Haplic Kastanozem; **Figure 3c-d; Supplemental Table 1**). Next, we separated the DAPs into up- and down-regulated proteins. At the SA site, we find a relatively equal distribution of up- and down-regulated DAPs, with slightly more down-regulated DAPs at the highest Humalite rate (**Figure 3b**). By contrast, at the BR site we find a greater number of down-regulated DAPs with any amount of Humalite (**Figure 3b**). We next investigated patterns of protein abundance change across both sites by generating a heatmap of all reps (**Supplementary Figure S1**). Strikingly, we observed opposite abundance changes between the two field sites, indicating different molecular responses based on site. As the plants were sampled at slightly different developmental stages (7-8 node stage at SA and 13 node stage at BR), our analyses primarily focus on within site differences induced by different levels of Humalite, rather than analyses of between site differences.

**Figure 3.**
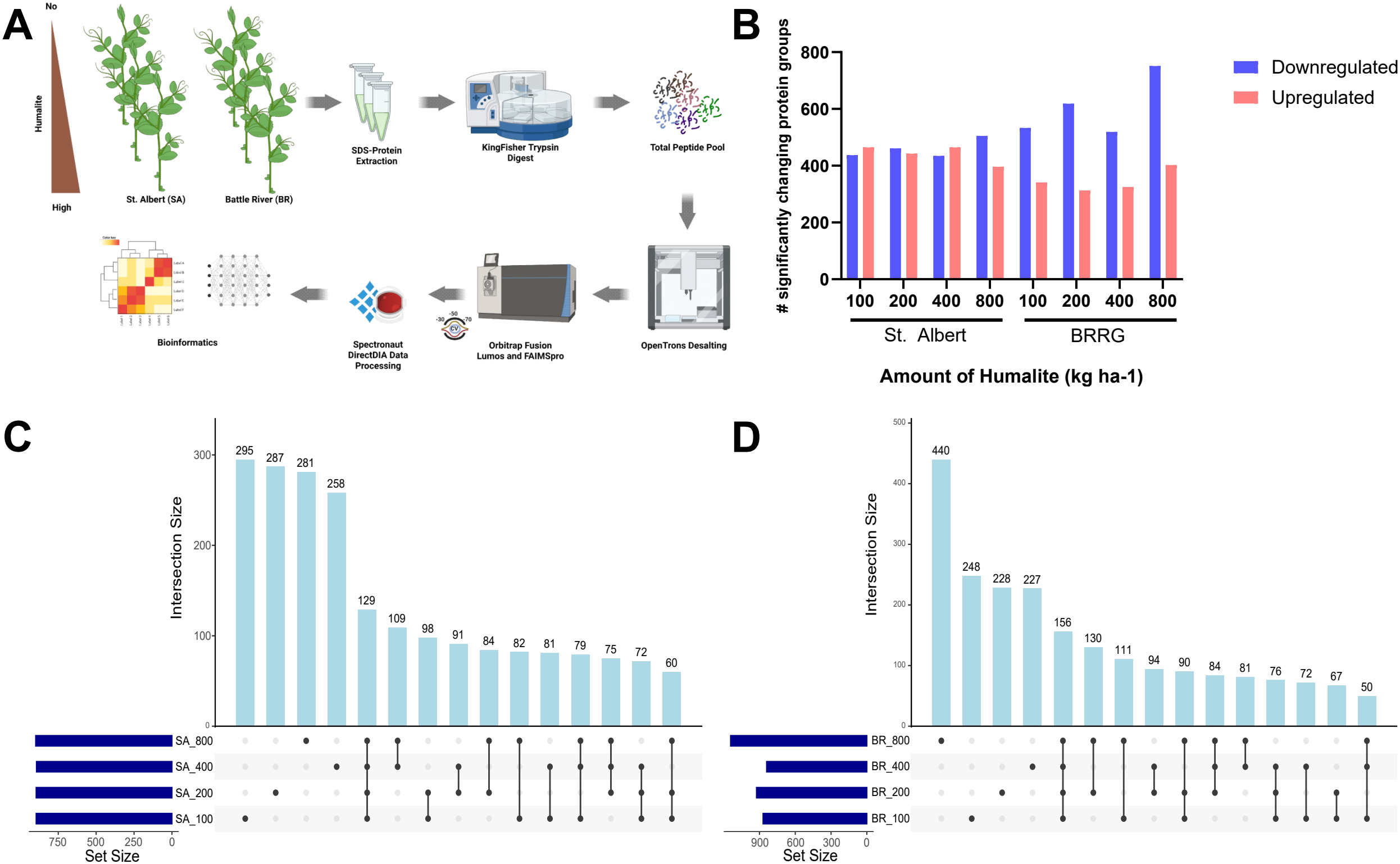
Quantitative proteomic workflow and quantification. (A) Diagram depicting quantitative proteomics workflow for field sampling and sample processing. (B) Number of significantly changing proteins with the different amounts of Humalite in comparison to no Humalite. Blue and red bars indicate downregulated and upregulated proteins, respectively. (C-D) Upset plots indicating the number of proteins significantly chaging in abundance with the indicated amount of Humalite in comparison to No Humalite addition at the St. Albert site (SA; C) and Battle River Research Group (BR; D).

We next performed fuzzy means clustering using z-score normalized MS2 quantity values to determine trends in protein groups with increasing Humalite at the SA (**Figure 4A**) and BR (**Figure 5A**) field sites, respectively. This resolved 4 clusters at each site. We next performed a Gene Ontology (GO) enrichment analysis of each of cluster at both field sites. For the SA site (**Figure 4A**), we were particularly interested in Cluster 1, which exhibited DAPs with a decreasing abundance as the level of Humalite increased. This was enriched for the GO terms “*One-Carbon Metabolic Process*” (GO:0006730), and “*Translation*” (GO:0006412). Additionally, Cluster 3, which possessed the greatest number of DAPs, exhibited an increase in abundance with increasing amounts of Humalite. This cluster was enriched for GO terms “*Glutathione Metabolic Process”* (GO:0006749), “*mRNA Processing”* (GO:0006397), “*Protein Phosphorylation”* (GO:0006468), “*Protein Autoprocessing*” (GO:0016540), and “*RNA Splicing*” (GO:0008380).

**Figure 4.**
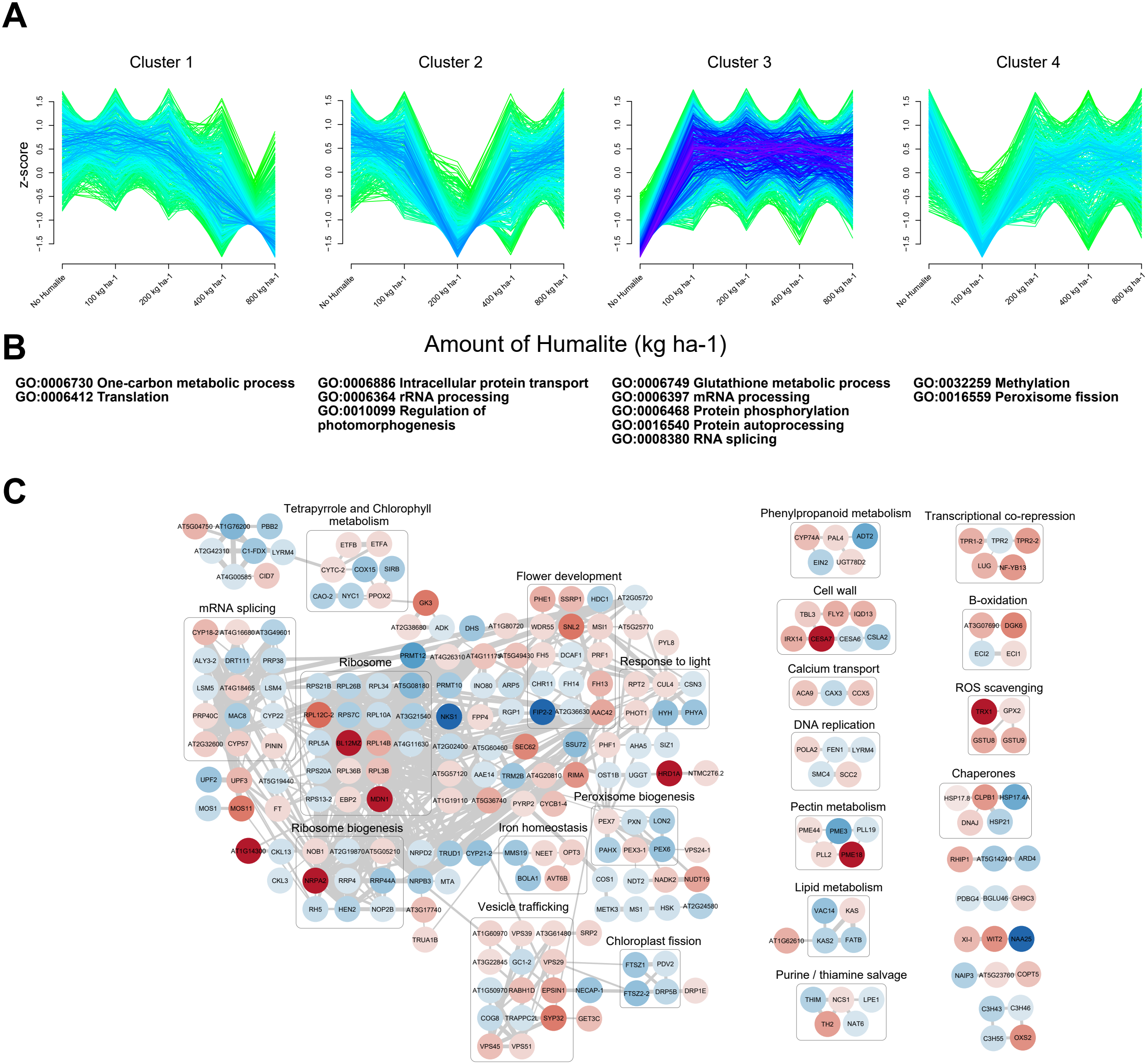
Proteome-level changes in St. Albert peas with Humalite addition. A) Fuzzy means cluster analysis of significantly changing proteins induced by Humalite in St. Albert field site (z-score, Benjamini-Hochberg-corrected ANOVA p-value <0.05) B) Selected enriched GO biological process categories for Cluster 1-4 (p-value <0.01) C) STRING-DB association network of significantly changing proteins with edge score >0.7. Nodes with edges below this threshold or with less than 2 connections were removed. Node colour represents a scale from blue (downregulated) to red (upregulated) averaging across all Humalite concentrations. Highlighted node clusters were categorized with assistance from the STRING-DB functional annotation.

**Figure 5.**
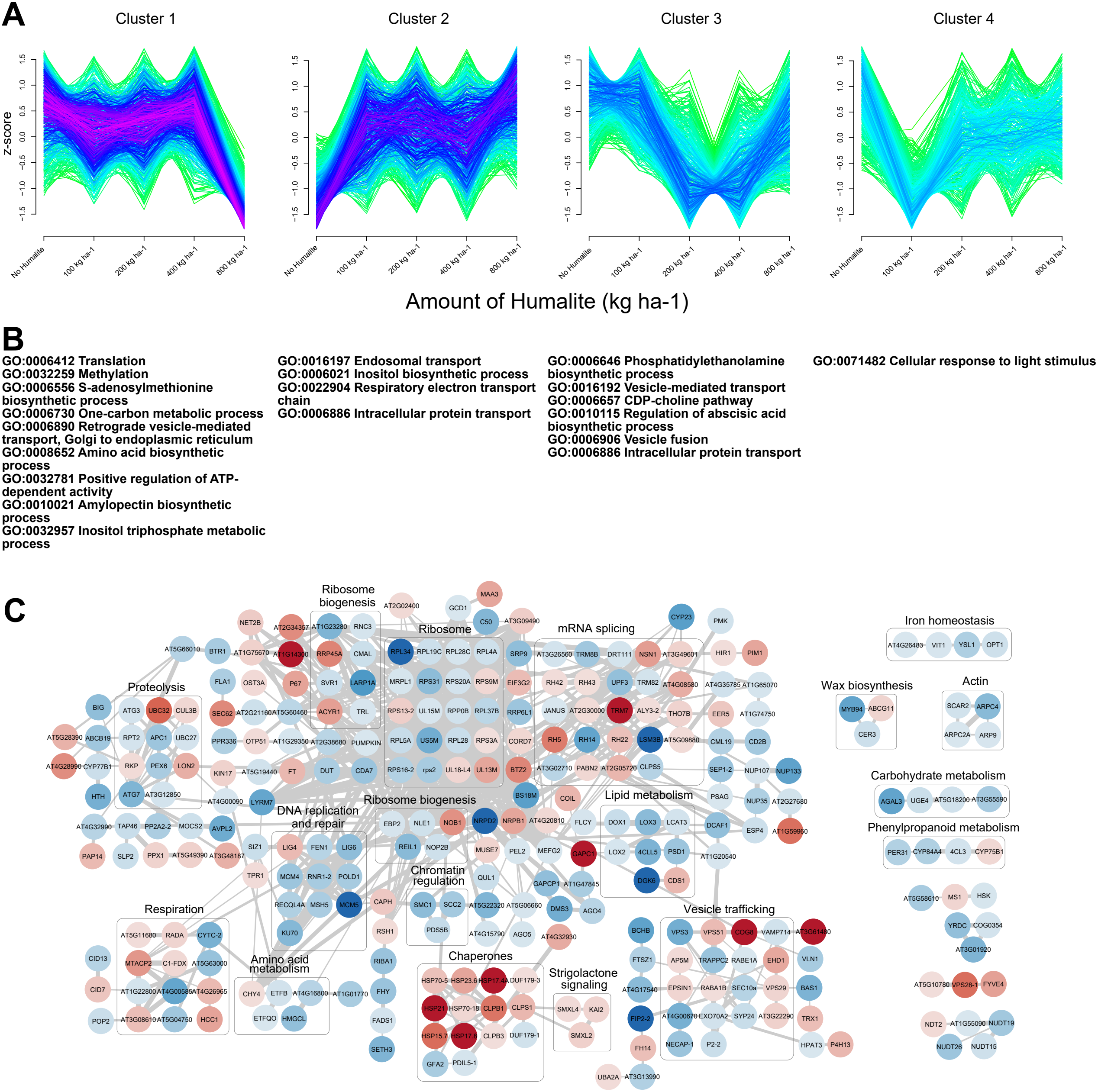
Proteome-level changes in Battle River Research Group peas with Humalite addition. A) Fuzzy means cluster analysis of significantly changing proteins induced by Humalite in Battle River Research Group field site (z-score, Benjamini-Hochberg-corrected ANOVA p-value <0.05) B) Selected enriched GO biological process categories for Cluster 1-4 (p-value <0.01) C) STRING-DB association network of significantly changing proteins with edge score >0.7. Nodes with edges below this threshold or with less than 2 connections were removed. Node colour represents a scale from blue (downregulated) to red (upregulated) averaging across all Humalite concentrations. Highlighted node clusters were categorized with assistance from the STRING-DB functional annotation.

At the BR site, Cluster 1 consisted of DAPs which were decreasing with an increase of Humalite. Here, enriched for GO term biological processes including: “*Translation*” (GO:0006412), “*Methylation*” (GO:0032259), “*S-Adenosylmethionine Biosynthetic Process*” (GO:0006556), “*One-Carbon Metabolic Process*” (GO:0006730), “*Retrograde Vesicle-Mediated Transport, Golgi to Endoplasmic Reticulum*” (GO:0006890), “*Amino Acid Biosynthetic Process*” (GO:0008652), “*Positive Regulation of ATP-Dependent Activity*” (GO:0032781), “*Amylopectin Biosynthetic Process*” (GO:0010021), and “*Inositol Triphosphate Metabolic Process*” (GO:0032957). Alternatively, Cluster 2 possessed DAPs that were of increasing abundance with increasing Humalite. This cluster was enriched for the following GO terms: “*Endosomal Transport*” (GO:0016197), “*Inositol Biosynthetic Process*” (GO:0006021), “*Respiratory Electron Transport Chain*” (GO:0022904), and “*Intracellular Protein Transport*” (GO:0006806).

Of particular interest was the enrichment of GO term “*Protein Phosphorylation*”, amongst DAPs that were increasing in abundance with increasing Humalite at the SA site (**Figure 4A**). Targeted analysis of the genes comprising this GO resolved a series of protein kinases (**Supplementary Figure 2A)**. Interestingly, many of the protein kinases that were up-regulated with Humalite at the SA site, were down-regulated or unchanging with Humalite addition at the BR site. These include protein kinases associated with ABA and osmotic stress signaling, such as CALCIUM-DEPENDENT PROTEIN KINASE 10 (CPK10, Psat4g054120; (Zou *et al*., 2015), COLD-RESPONSIVE PROTEIN KINASE 1 (CRPK1, Psat1g002240; (Liu *et al*., 2017), MAP KINASE 9 (MPK9, Psat7g001800; (Jammes *et al*., 2009), and TRANS-MEMBRANE KINASE 4 (TMK4, Psat5g099200 (Li *et al*., 2021), which is known to be involved in auxin signaling (Wang *et al*., 2020). Several of these protein kinases are also involved in light, hormone and/or development processes, including PHOTOTROPIN1 (PHOT1, Psat5g281640), which is involved in blue light perception (Kinoshita *et al*., 2001), SCRAMBLED/STRUBBELIG (SCM; Psat1g208360), which was one of the highest up-regulated proteins in the SA site upon Humalite addition, is involved in leaf patterning during development (Lin *et al*., 2012), and NUCLEAR DBF2-RELATED 2 (NDR2; Psat6g061440), which is involved in development and germination in Arabidopsis (Zhou *et al*., 2021). Finally, we also resolve protein kinases related to nutrient acquisition or sensing, including NOD FACTOR PERCEPTION (NFP; Psat6g102960), an important component of the symbiosis signaling pathway in legumes (Amor *et al*., 2003) and SUCROSE-INDUCED RECEPTOR KINASE1 (SIRK1; Psat5g066800), which has a key role in sucrose signaling (Wu *et al*., 2013). The up-regulation of these protein kinases at the SA site and not the BR site indicates that Humalite induces environmentally-gated development, nutrient sensing and ABA signaling changes.

To further resolve the biological processes changing with Humalite addition, we utilized STRING-DB to perform an association network analysis for each field site (**Figure 4B**, **Figure 5B**). To facilitate this, we first determined Arabidopsis AGIs that were the closest homologs to the pea gene identifiers as Arabidopsis has more genetic resources available for these analyses.

We were able to convert 73% (5380/7327) of the quantified pea to Arabidopsis gene identifiers. We coloured the nodes of the association network by down- or up-regulation, based on the average Log2FC changing with Humalite, and only included those DAPs that were significantly changing in abundance in at least two Humalite concentrations. Similar to our GO term analysis above, this analysis revealed clear changes in mRNA splicing and vesicle trafficking at both field sites. At the SA site, we resolve DAPs related to development, such as cell wall proteins and flower development proteins, as well as DAPs involved in ROS scavenging and tetrapyrrole and chlorophyll metabolism. At the BR site, we note a striking up-regulation of chaperone proteins and proteins related to strigolactone signaling processes. Overall, our enrichment and association network analyses identify dramatic Humalite-induced changes in protein abundance across both field sites, with the SA site showing up-regulation of terms to do with growth and development, and the BR site to do with stress signaling.

### Overlap with a comparable wheat - Humalite field trial

We recently published results of a field trial investigating the impacts of Humalite on wheat with, and without, the simultaneous addition of urea fertilizer (Grubb *et al*., 2025). Correspondingly, we were interested in determining the degree of similarity between the DAPs in each study to determine the general effects of Humalite. Within each amount of urea (No, Half and Full recommended), we note a limited overlap of 4-5% of the DAPs for either the SA or BR sites (**Figure 6**). We further determined the biological processes of these overlapping proteins and performed a GO term enrichment analysis. Interestingly, this resolved an enrichment of proteins related to “*Response to Salt Stress*” (GO:0009651), pointing to an induction of osmotic stress and ABA signaling proteins as a result of Humalite addition. We also note enriched GO terms related to growth and development, particularly for the SA site, as well as response to heat, protein folding and proteolysis at the BR site, which aligns with its lower amount of seaonal precipitation. Overall, these results point to Humalite generally inducing osmotic and ABA response proteins, developmental responses, and heat shock responses in the field, regardless of crop or soil type nor precipitation-level. Correspondingly, this may be why Humalite agronomic studies capturing drought conditions saw a measurable yield increase (Nallanthighal *et al*., 2024). Together with our molecular proteomic data across wheat (non-legume) and pea (legume), this would indicate that Humalite consistently functions as an abiotic stress mitigation substance rather than a biostimulant that has additive benefits for seasonal yield.

**Figure 6.**
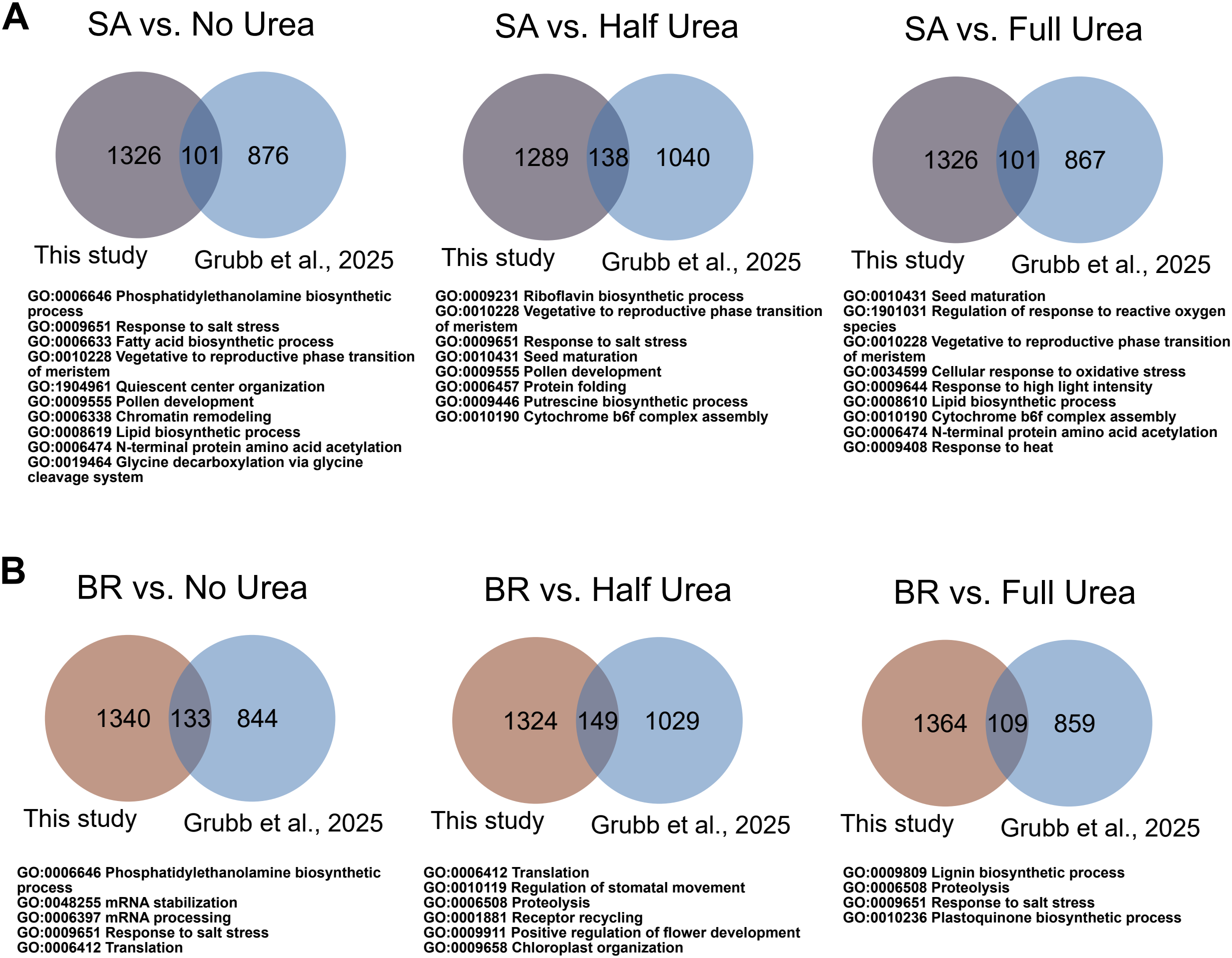
Overlap of protein abundance changes for this study and wheat Humalite field trial. A-B) Venn diagrams depicting the number of significantly chaning proteins (Log2FC <-0.58 or >0.58) that are overlapping between the St. Albert (SA) field site (A) or the Battle River (BR) field site and the wheat Humalite study (Grubb et al., 2025) with No Urea, Half Urea and Full Urea. Underneath are the enriched GO terms for the proteins overlapping (p<0.01).

## DISCUSSION

The humic-based product, Humalite, has been shown to boost plant growth and development leading to yield increases for several crop species including wheat (Rathor *et al*., 2024a,b), barley (Laskosky *et al*., 2020), canola (Rathor *et al*., 2025), and pea (Rathor *et al*., 2024c) under controlled greenhouse experiments. Recently, Nallanthighal *et al.,* (2024) published a 3-year field study using canola and wheat where they reported variable impacts of Humalite on yield across different field sites, including the same SA and BR sites used in the present study (Nallanthighal et al. 2024). Despite the variable yield outcomes, our companion proteomics study (Grubb *et al*., 2025) using the wheat grown at the SA site in this study, identified dramatic proteome changes with Humalite addition, including changes in carbon and nitrogen metabolism, iron-sulfur cluster assembly and stress responses, noting drastic changes in vesicle trafficking and protein folding / heat shock responses. Interestingly, most of these processes were up-regulated when Humalite was applied with ‘No Urea’, whereas they were concomitantly down-regulated when added in combination with ‘Half’- or ‘Full’ recommended urea fertilization. Thus, Humalite appeared to function best in wheat in the field under conditions with lower nutrients.

### Humalite induces changes in proteins related to osmotic stress and ABA signaling

Humic substances have been previously reported to increase the concentration of abscisic acid (ABA) in cucumber roots, dependent on ethylene and auxin (IAA;(Mora *et al*., 2014), also leading to enhanced shoot growth, which could be abolished by the application of ABA inhibitors (Olaetxea *et al*., 2015). Additionally, humic acids have been shown to increase defense hormones including ABA, leading to improved salt stress tolerance in perennial ryegrass (*Lolium perenne;* (Meng *et al*., 2023). Although not identified as an enriched process through our GO term analysis, we identified ABA signaling and response to salt stress as biological processes enriched in the proteins which overlap between the present study and our previous wheat field study with Humalite (Grubb *et al*., 2025), indicating a general role for Humalite in inducing osmotic stress signaling pathways regardless of crop type. Humalite has been suggested to improve crop yield particularly in dry years (Nallanthighal *et al*., 2024), thus a general up-regulation of osmotic stress and ABA signaling proteins seem to be a generalizable outcome of Humalite addition across different crop species as well as different soil zones.

One of the overlapping proteins between our present study and our previous wheat field Humalite study was SNF1-RELATED PROTEIN KINASE 2.5 (SnRK2.5; Psat5g057480; **Figure 6**). Independent of ABA, SnRK2.5 has been shown to be activated by osmotic stress, where it phosphorylates PIN-FORMED2 (PIN2), leading to its vesicle trafficking, vacuolar targeting and auxin transport, adjusting auxin flux in response to water availability (Zhang *et al*., 2026). In the present study in peas, SnRK2.5 was up-regulated at both field sites with Humalite addition, as well as in the wheat field study (Grubb *et al*., 2025) when Humalite was added under the ‘No Urea’ treatment. We additionally noted an up-regulation of proteins involved in strigolactone signaling in the BR field, where strigolactones and karrikins have been linked to cold tolerance through SnRK2.5 (Liu *et al*., 2023), as well as to salinity and drought stress (Ha *et al*., 2014), suggesting SnRK2.5 up-regulation is aiding in the plant’s Humalite-induced resilience against osmotic stress.

Another protein showing overlap in both crop studies was RESPONSIVE TO DESSICATION 22 (RD22; Psat6g033960), which was up-regulated in both pea fields and down-regulated in the wheat – ‘Half Urea’ treatment (Grubb *et al*., 2025). RD22 is up-regulated in ABA-mediated osmotic stress responses (Yamaguchi-Shinozaki and Shinozaki, 1993), however its knockout increases the plant’s moisture stress tolerance, suggesting it acts to suppress the drought stress response (Harshavardhan *et al*., 2014). Thus, its up-regulation in our pea study may indicate a controlled regulation of the osmotic stress response by Humalite to balance growth with stress response.

In addition to those proteins which we identified as overlapping with our previous wheat field Humalite study, we additionally noted several protein kinases involved in ABA and osmotic stress signaling that were differentially regulated with Humalite addition (**Supplementary Figure 2A**). One of these protein kinases was CALCIUM-DEPENDENT PROTEIN KINASE10 (CPK10; Psat4g054120), which shows more tolerance to drought stress when over-expressed in Arabidopsis (Zou *et al*., 2015). We observed CPK10 up-regulated in pea grown at the SA site. COLD-RESPONSIVE PROTEIN KINASE1 (CRPK1; Psat1g002240) was also up-regulated, but only pea grown at the SA site (**Supplementary Figure 2A**). CRPK1 is known to phosphorylate 14-3-3 proteins to transduce cold signal from plasma membrane to the nucleus to modulate CBF stability and allow the plant to adjust to cold stress (Liu *et al*., 2017). The plant responds similarly to cold as it does to osmotic stress (Qian *et al*., 2024), thus this induction of CRPK1 in response to Humalite may be increasing the plant’s tolerance to osmotic stress. We additionally note up-regulation of MAP KINASE9 (MPK9; Psat7g001800) in pea only at the SA site with Humalite addition (**Supplementary Figure 2A**). MPK9 is a MAP kinase expressed in guard cells that positively regulates ROS-mediated ABA signaling (Jammes *et al*., 2009), providing further evidence for Humalite-induced ABA signaling pathways and osmotic stress tolerance. Osmotic stress signaling can be linked to auxin signaling as previously discussed above for the SnRK2.5 signaling pathway. TRANSMEMBRANE KINASE4 (TMK4; Psat5g099200) is up-regulated in peas grown at the SA site and down-regulated in peas grown at the BR site with Humalite addition (**Supplementary Figure 2A**). TMK4 functions in auxin signaling where its phosphorylation of TAA1 can function to block auxin biosynthesis acting in a regulatory loop (Wang *et al*., 2020). In addition, TMK4 negatively regulates ABA signaling through phosphorylation of ABI2 to enhance its activity (Li *et al*., 2021). Thus, the down-regulation of TMK4 in peas at the BR site may indicate decreased regulation of ABA signaling allowing the plants in the drier BR field to tolerate the drought stress.

Finally, we note that an up-regulation of the ABA receptor PYROBACTIN RESISTANCE1-LIKE8 (PYL8; Psat5g079360) at both field sites (**Supplementary Table 1).** This may be related to ABA-induced leaf senescence, which could benefit drought resistance by generating osmotic potential causing water to preferentially go toward developing tissues (Zhao *et al*., 2016). Overall, these results indicate a role for Humalite in altering ABA and osmotic stress signaling pathways, and their overlap with proteome changes in our previous wheat Humalite study (Grubb *et al*., 2025) indicate a general role across multiple crop species.

### Humalite primes stress responses through up-regulation of heat shock proteins and vesicle trafficking

Humic acids have been previously reported to enhance heat stress tolerance through activation of heat shock proteins and other chaperones by up-regulation both at the transcript level (Cha *et al*., 2020, 2021) and at the protein level (Roomi *et al*., 2018; Nunes *et al*., 2019). In our wheat field study with Humalite, we also observed an up-regulation of several heat shock and chaperone proteins with Humalite addition, particularly under the ‘No’ and ‘Half’ urea treatments, where they were down-regulated under ‘Full’ urea treatment (Grubb *et al*., 2025). We additionally saw changes in protein abundance for several heat shock proteins (**Figure 4-5**). In particular, many of these heat shock proteins were significantly up-regulated with Humalite addition at the BR site, whereas they were down-regulated or unchanging at the SA site (**Figure 4-5**). These included HEAT SHOCK PROTEIN (HSP)101 (Psat4g047480), HSP15.7 (Psat2g046440), HSP17.4 (Psat2g036480), HSP23.6 (Psat4g136720), HSP70-18 (Psat3g049760), HSP70-5 (Psat3g178000) and HSP21 (Psat5g073280). We also observed overlap of the heat shock proteins HSP101 and HSP23.6 with our wheat field study, where they were up-regulated under ‘Half’ urea and down-regulated under ‘Full’ urea treatments (Grubb *et al*., 2025). Previous studies have noted humic acids as having a eustress priming effect, up-regulating stress responses for plants to better cope with any stress experienced later and increase overall yield during their growing season (van Tol de Castro *et al*., 2021). Our results indicate that this response is particularly relevant under the more stressful drier field conditions experienced by peas at the BR site as this is where we observe the greatest up-regulation of these heat shock proteins.

Another stress-related response that we commonly observed between this study and our previous wheat field one (Grubb *et al*., 2025) was drastic changes in vesicle trafficking proteins. This had also previously noted in proteomic studies with other humic acid sources performed in other plant species (Roomi *et al*., 2018; Nunes *et al*., 2019). Interestingly, we did not observe much overlap in changing proteins related to vesicle trafficking with the previous wheat study. In particular, we noted an enrichment of proteins involved in retrograde vesicle-mediated transport, from Golgi to ER among proteins that are down-regulated at the BR site (**Figure 5A**). In particular among these, we see many vacuolar protein sorting (VPS) proteins, including VPS3 (Psat4g204440), VPS29 (Psat2g025840), VPS45 (Psat7g096680) and VPS51 (Psat6g161800), which tended to be up-regulated at the SA site and down-regulated at the BR site. In general, these results showed that different field conditions can have different impacts on vesicle trafficking machinery.

### Humalite induces site-specific proteome-level changes in growth, development and flowering processes

Along with stress responses, we additionally observed changes associated with hormone signaling and processes related to plant growth, development, and flowering with the addition of Humalite, particularly at the SA site. Our proteome changes indicate alteration of proteins involved in growth and development which may have manifested given different environmental conditions, perhaps after the time of our sampling. Although Nallanthighal *et al*. (2024) found variable year-to-year yield outcomes with Humalite addition that varied based field site, our companion proteomics study showed dramatic proteome-level changes in many proteins related to growth and development and metabolic processes in wheat in the field with Humalite addition (Grubb *et al*., 2025), suggesting proteome changes related to growth and development even when it doesn’t manifest in a final increased yield.

Several proteins associated with flowering were up-regulated in pea grown at the SA site, whereas they were down-regulated in pea at the BR site (**Supplemental Figure 2B**). POLLEN-PISTIL INCOMPATIBILITY2 (POP2) is a transaminase protein which degrades GABA and contributes to regulation of pollen tube growth (Palanivelu *et al*., 2003). POP2 additionally plays a role in salt stress tolerance (Renault *et al*., 2010). In our data, we observe an up-regulation of POP2 (Psat7g179360) at the SA site, but a down-regulation at the BR site (**Supplementary Figure 2B**), suggesting it may be regulating the vegetative to reproductive phase and also the salt stress response of the plants with Humalite.

One of the protein kinases changing most significantly within our dataset was the SCRAMBLED (SCM; Psat1g208360) protein (**Supplementary Figure 2A**), which has been shown to mediate multiple developmental processes including cell fate determination in root epidermis, silique abscission, inflorescence growth, ovule morphogenesis and tissue morphology (Kwak *et al*., 2015). SCM was highly up-regulated at every level of Humalite application in pea at the SA site, suggesting up-regulation of multiple organ developmental processes. However, it was down-regulated at almost every level of Humalite at the BR site, suggesting the Humalite-induced induction of these developmental processes may be dependent on the field conditions. The more stressful conditions at the drier BR site combined with acidic pH may negate the developmental induction effects of Humalite seen at the SA site. TOPLESS-RELATED2 (TPR2; Psat3g147040) was up-regulated in both fields, and it acts as a transcriptional co-repressor with AFP2 to delay flowering time (Chang *et al*., 2019), thus its up-regulation with Humalite may serve to delay flowering time to allow the peas more time in the vegetative phase.

We additionally observed enrichment “*Vegetative to Reproductive Phase Transition of Meristem*” (GO:0010228) in the over-lapping proteins between the SA site with Humalite and all levels of urea in our previous wheat Humalite study (**Supplementary Figure 6**; (Grubb *et al*., 2025). This may suggest a general role for Humalite in promoting developmental processes under good environmental conditions, such as those experienced by pea plants at the SA site. One of these overlapping proteins included the SCM protein discussed above, which showed up-regulation with the highest level of Humalite under ‘Half Urea’, and up-regulation at all levels of Humalite with ‘Full Urea’ (Grubb *et al*., 2025), further implying that Humalite can function to promote plant growth and developmental processes under conditions where nutrients and water are plentiful. Another key protein showing overlap was PROTEIN ARGININE METHYLTRANSFERASE10 (PRMT10; Psat1g026600), which functions in promoting flowering by repressing FLOWERING LOCUS C (FLC; (Niu *et al*., 2012). Within our dataset, PRMT10 was down-regulated at the SA site, and in our wheat study was down-regulated with Humalite under ‘Half’ urea, potentially acting to suppress flowering and maintain the vegetative phase under good developmental conditions. Interestingly, we also observe proteome level changes for AERIAL ROSETTE1 (ART1; Psat6g099360), which is up-regulated with highest level of Humalite at the SA site but down-regulated at the BR site. ART1 functions to activate FLC, delaying the flowering transition (Poduska *et al*., 2003). Its down-regulation at the BR site may promote flowering under environmental conditions that are less ideal, leading to the reduced yield we observed at this field site (**Figure 2**). In line with this, we also observe up-regulation of FLOWERING LOCUS T (FT; Psat1g096760) at the BR site, which also functions to promote flowering (Koornneef *et al*., 1998). Overall, our results indicate Humalite-induced growth, development and flowering processes are site specific, maintaining vegetative phase under good conditions and promoting flowering and reproductive phase transition under poorer growth conditions.

### Humalite influences nutrient acquisition and metabolism

Many studies have shown a role for humic acids in stabilizing ammonium to improve N bioavailability (Ahmed *et al*., 2006; Dong *et al*., 2009; Rose *et al*., 2014; Zhang *et al*., 2019; Laskosky *et al*., 2020; Shen *et al*., 2020b), as well as slowing urea hydrolysis and enhancing ammonium retention (Guerrero-Zurita *et al*., 2026). Phosphorus has also been shown to be more bioavailable with humic acid application through increasing phosphatase activity of soil microorganisms (Sharma *et al*., 2013) in addition to reducing sorption and increasing desorption of soil phosphate ions (Zhu *et al*., 2018). Our previous field study in wheat with Humalite implicated changes in nutrient sensing through TARGET OF RAPAMYCIN (TOR) as well as nitrogen and carbon metabolism being up-regulated particularly under lower nutrient conditions and a role for Fe-S proteins (Grubb *et al*., 2025). In the present study, the use of peas, a leguminous plant which associates with nitrogen fixing beneficial bacteria, presented an interesting opportunity to understand whether nutrient sensing and metabolism was similarly impacted by Humalite.

Interestingly, we don’t observe much of the nutrient sensing through the TOR signaling pathway as we had observed previously (Grubb *et al*., 2025), however we do observe abundance changes in key nutrient transporters and proteins involved in iron homeostasis (**Figure 4-5**). Humic acids can bind to heavy metals such as iron, zinc and manganese in the soil (Shen *et al*., 2020a). Iron transport appeared to be up-regulated at the SA site with Humalite, whereas all iron signaling proteins down-regulated at the BR site, suggesting site-specific differences in iron uptake. In particular, OLIGOPEPTIDE TRANSPORTER3 (OPT3; Psat4g003080) and ASPARAGINE-GLUTAMATE-GLUTAMATE-THREONINE (NEET; Psat1g109280) were up-regulated at the SA site, whereas VACUOLAR IRON TRANSPORTER1 (VIT1; Psat7g007520), YELLOW STRIPE LIKE1 (YSL1; Psat6g053280) and OPT1 (Psat2g006680) were down-regulated at the BR site. In addition, the Fe-S cluster proteins IRON-SULPHUR DOMAIN11 (ISD11; Psat3g200920) and HOMOLOG OF E.COLI BOLA 1 (BOLA1; Psat1g121480) were down-regulated at both field sites. We had previously observed up-regulation of the OPT3 iron transporter in our wheat Humalite study under the Humalite treatment with ‘No’ urea (Grubb *et al*., 2025), suggesting Humalite can alter iron uptake.

Regarding N uptake, we observe abundance changes in two nitrate or ammonium transport proteins. Firstly, we observe proteome-level changes in NITRATE TRANSPORTER1 / PEPTIDE TRANSPORTER FAMILY 6.2 (NPF6.2; Psat4g038520) abundance, showing up-regulation at the SA site and with the highest amount of Humalite at the BR site. NPF6.2 is a nitrate transporter at the leaf petiole in Arabidopsis, with a role for root/shoot distribution of potassium (Morales de los Ríos *et al*., 2021), indicating potential for increased nitrate and potassium uptake and distribution with Humalite in the field. Additionally, the ammonium transporter AMMONIUM TRANSPORTER 1;5 (AMT1;5; Psat1g024160) was up-regulated at the BR site. As peas are associated with biological nitrogen fixation of rhizobia, we also investigated whether any symbiosis-related proteins were changing in abundance. In particular, we observe NOD FACTOR PERCEPTION (NFP; Psat6g102960) showing up-regulation at the SA site, but down-regulation at the BR -site under the highest Humalite concentration. In *Medicago truncatula*, NFP is important for early-stage perception of rhizobia (Amor *et al*., 2003). In addition to NFP, we observe down-regulation of the nuclear pore complex protein NUCLEOPORIN133 (NUP133; Psat2g005000) at both field sites. NUP133 is essential for both root nodulation and arbuscular mycorrhizal colonization in legumes (Kanamori *et al*., 2006). Taken together these may indicate Humalite influencing the perception of rhizobia and altering its colonization. Although we did not observe differences in nodulation with Humalite, it warrants further investigation in future studies. For example, understanding effects on nitrogenase activity and colonization efficiency at different stages with Humalite to further understand its impacts on symbiosis in leguminous crops.

In addition to nitrogen uptake, our data show changes in abundance of several phosphate transporters with Humalite addition at our field sites including PHOSPHATE TRANSPORTER 2;1 (PHT2;1; Psat4g115400), PHT4;4 (Psat4g202920), PHT5;3 (Psat6g195520) and PHF1 (Psat6g174200). PHT2;1 was down-regulated at both field sites and represents a low-affinity phosphate transporter (Daram *et al*., 1999). PHT4;4 was up-regulated with the highest level of Humalite in both field sites, and overlapped with our wheat field study showing up-regulation with Humalite under ‘No’ urea and down-regulation under ‘Half’ urea (Grubb *et al*., 2025), suggesting specific up-regulation under low nutrient conditions. PHT4;4 is specifically plastid-localized and may alternatively play a role in ascorbate transport, potentially allowing increased tolerance to high intensity light stress, rather than phosphate transport (Miyaji *et al*., 2015). Thus, its up-regulation may indicate more of a stress priming response with Humalite rather than nutrient responses in this case. PHT5;3 was down-regulated with Humalite under both field sites. PHT5s are vacuole-localized (Liu *et al*., 2016b), thus this may represent a decrease in vacuolar transport of phosphate with increased availability. Finally, we observed up-regulation of PHF1, the high affinity phosphate transporter (González *et al*., 2005) only at the SA site, suggesting phosphorus uptake may be better facilitated at the site with better environmental conditions.

Finally, we observed down-regulation of the potassium transporter POTASSIUM TRANSPORTER2 (KT2; Psat5g069040) at the SA site and changes in abundance of the sulphate transporters, SULFATE TRANSPORTER 3;4 (SULTR3;4; Psat7g252760) and SULTR4;2 (Psat3g185920) with Humalite, suggesting changes in potassium and sulphate signaling with Humalite. Overall, our results suggest that Humalite can impact macronutrient and micronutrient uptake and acquisition to varying degrees under different environmental conditions, likely due to increasing bioavailability in the soil by humic acids. Although these nutrient transporters show changes in abundance, they are also highly regulated by post-translational modifications, thus interesting future studies examining phosphorylation sites may be interesting to fully understand the impact of Humalite on nutrient signaling.

## CONCLUSIONS

We investigated the impact of Humalite addition on pea grown at two different field sites. We present a comprehensive analysis of yield and proteome changes, where one of the field sites had a lower soil pH and drier growth season, in addition to drawing comparisons to our previous study in wheat, which revealed some common mechanisms. In particular, we note concurrent changes in ABA signaling and response to osmotic and salt stress related proteins such as heat shock proteins, across species, which may represent a generalized stress priming mechanism for Humlalite. We additionally note changes to developmental and flowering signaling programs and finally changes to proteins involved in acquisition and uptake of key macronutrients. In particular, we highlight the need for studying the impact of soil amendments in a field environment as well as pairing agronomy with proteomic analyses as we did not see changes in the yield despite yield boosts observed when using Humalite in the greenhouse. Although challenging, field proteomic studies such as this are becoming increasingly more feasible with the development of high throughput proteomic technologies, ultimately expanding new frontiers for our understanding of crops in the field and the development of climate resilient genetics. More specifically, our results can be used to inform agricultural producers on the optimal Humalite application dependent on field condition in pea and provide a clearer picture of how Humalite impacts crops molecularly when obvious changes in yield are not apparent.

## ACKNOWLEDGEMENTS

The authors thank MITACs and Canada Foundation for Innovation (CFI) for funding. The authors also thank Jack Moore of the Alberta Proteomics and Mass Spectrometry Facility for assistance with mass spectrometer operation and maintenance as well as Salvador Lopez for all the help with field trial and harvesting. Finally, the authors thank WestMet Ag for co-funding the MITACs Accelerate project and for providing Humalite.

## AUTHOR CONTRIBUTIONS

LEG: Investigation; Formal Analysis; Methodology; Data curation & Visualisation, Writing & Editing.

LYG: Conceptualization; Field Trial; Wheat Growth and Harvesting; Reviewing & Editing; Funding Acquisition.

RGU: Conceptualization; Methodology; Supervision; Project Administration; Data curation; Writing & Editing; Funding Acquisition.

## DATA AVAILABILITY

The datasets that we have presented in this study are available in public repositories. All proteomic data has been submitted to the PRoteomics IDEntifications Database (PRIDE; https://www.ebi.ac.uk/pride/) with the project accession number: PXD088180

## SUPPLEMENTARY DATA

**Supplementary Figure S1. Heatmap of quantified protein abundance across all reps**

Heatmap with Euclidean clustering of all experimental reps across all treatments at St. Albert and Battle River Research Group (BRRG) field sites.

**Supplementary Figure S2. Heatmap of key proteins showing opposite regulation at the field sites**

Heatmap showing Log2FC of the indicated Humalite levels (100, 200, 400, or 800 kg ha-1) compared to No Humalite for protein kinases (A) and proteins involved in flowering (B). The Log2FC scale is from blue to red with blue indicating downregualted and red indicating upregulated.

**Supplemental Table S1. All Quantified and Significant Proteins**

