## Supplemental Figure 1 for "Quantitative proteomic investigation of field pea (*Pisum sativum*) responses to Humalite application in the field"

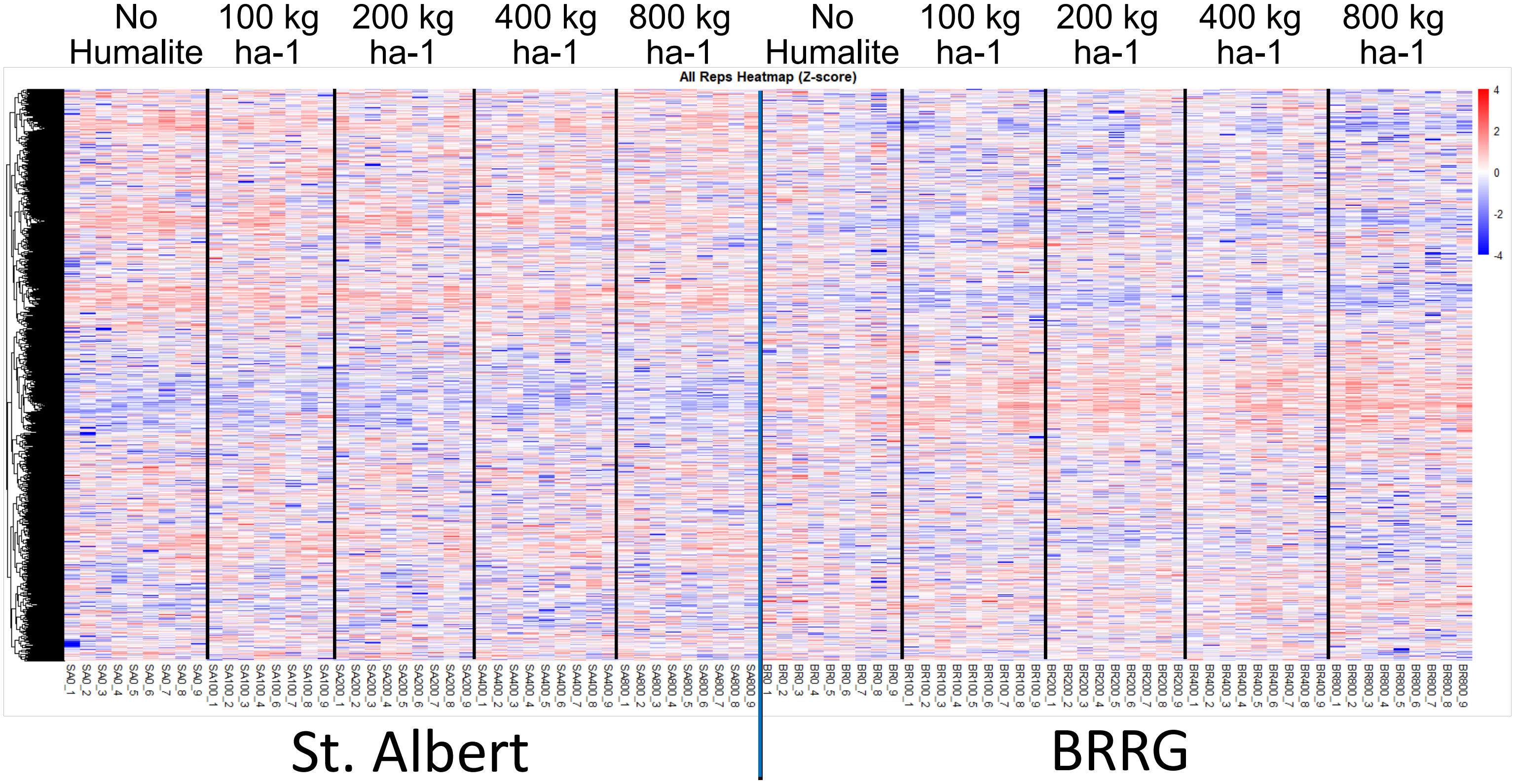


**Supplementary Figure S1. Heatmap of quantified protein abundance across all reps**

Heatmap with Euclidean clustering of all experimental reps across all treatments at St. Albert and Battle River Research Group (BRRG) field sites.
