## Supplemental Figure 2 for "Quantitative proteomic investigation of field pea (*Pisum sativum*) responses to Humalite application in the field"

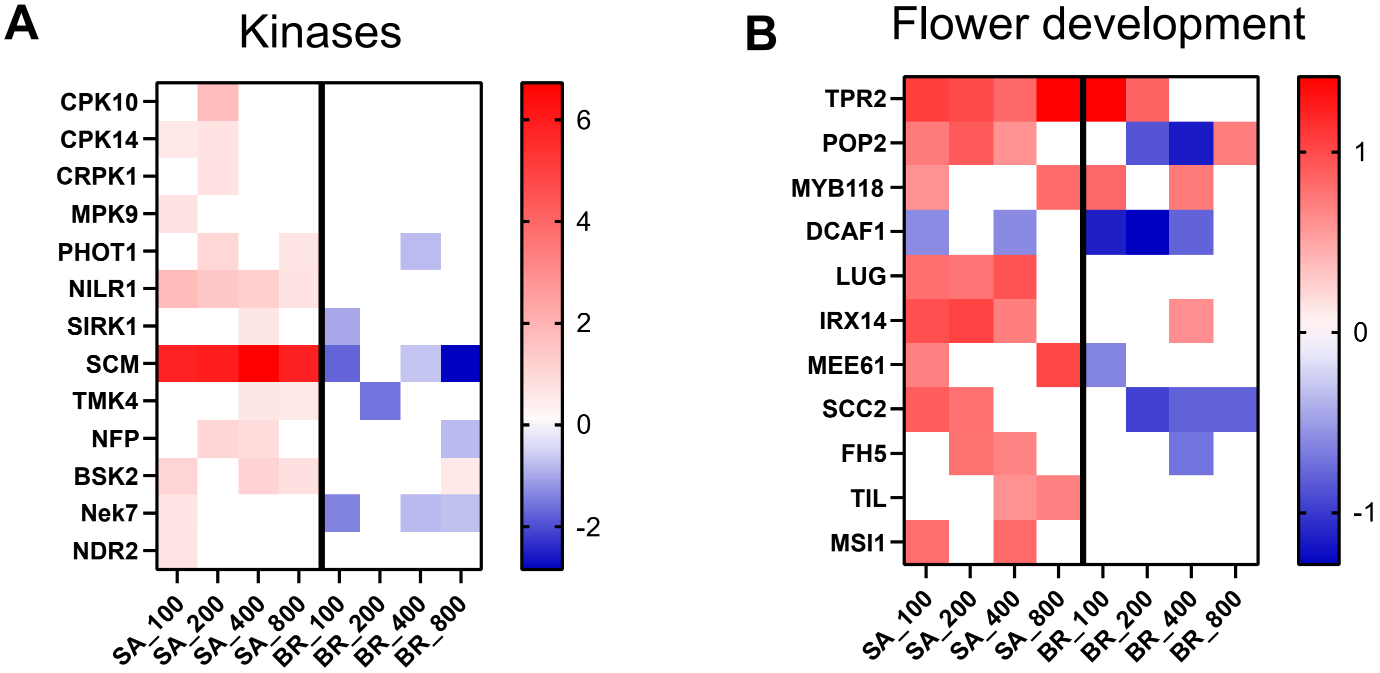


**Supplementary Figure S2. Heatmap of key proteins showing opposite regulation at the field sites**

Heatmap showing Log2FC of the indicated Humalite levels (100, 200, 400, or 800 kg ha-1) compared to No Humalite for protein kinases (A) and proteins involved in flowering (B). The Log2FC scale is from blue to red with blue indicating downregualted and red indicating upregulated.
